# Refining the assembly of CENP-A–independent kinetochores in Lepidoptera

**DOI:** 10.64898/2026.12.08.772159

**Authors:** Gaetan Cornilleau, Sundar Ram Sankaranarayanan, Ines Anna Drinnenberg

## Abstract

Kinetochores are macromolecular protein complexes that assemble on chromatin to connect chromosomes to spindle microtubules during mitosis and meiosis across species with diverse centromeric architectures. In most eukaryotes, kinetochore assembly is initiated by the centromere-specific histone H3 variant CENP-A. However, holocentric butterflies and moths have lost CENP-A, along with a few additional kinetochore components, while retaining homologs of most other conserved kinetochore proteins. Here, we complement previous analyses on the kinetochore organization in the silkmoth *Bombyx mori* and define the complete assembly hierarchy of its inner kinetochore. Focusing on the key kinetochore component CENP-T, we identify conserved regions that may stabilize kinetochore assembly and help recruit microtubule-binding outer kinetochore proteins. Beyond *B. mori*, the tools described here and previously may facilitate future investigations of kinetochore localization and assembly across other Lepidopteran species.

## Introduction

Centromeres display extensive architectural diversity across eukaryotes, yet they share a unifying function: they serve as platforms for the assembly of kinetochores, the macromolecular complexes that mediate spindle microtubule attachment and chromosome segregation (reviewed in [1,2]). In most eukaryotes, kinetochore assembly is initiated by the centromere-specific histone H3 variant CENP-A (also known as CenH3), which replaces canonical H3 in centromeric nucleosomes and thereby defines centromere identity[3–12].

CENP-A containing nucleosomes provide a foundation for the recruitment of the inner kinetochore, a set of protein complexes that directly associate with centromeric chromatin [13–15]. The inner kinetochore, in turn, recruits the outer kinetochore complex responsible for spindle microtubule binding [16–20]. While this overall hierarchical organization is broadly conserved, the composition of the inner kinetochore varies considerably among species.

In some model organisms, such as *Drosophila melanogaster*, *Caenorhabditis elegans* and *Arabidopsis thaliana,* the inner kinetochore is relatively simple, consisting largely of CENP-C protein [21–27]. This protein directly links CENP-A nucleosome with the Mis12 and Ndc80 subcomplexes of the outer kinetochore [19,20,28–30]. In contrast, vertebrates and fungi assemble a more complex inner kinetochore known as the constitutive centromere associated network (CCAN), which consists of approximately 16 proteins in humans and are organized into distinct subcomplexes [13–15,23,31]. Recent structural analyses have shown that the human CCAN can encircle linker DNA between nucleosomes and is anchored to centromeric chromatin primarily via CENP-C [32–34]. In addition, both CENP-C and the CCAN component CENP-T provide parallel linkages to the outer kinetochore through interactions with the Mis12 and Ndc80 complexes [17–19,35,36].

Another variation of inner kinetochore organization is found in Lepidoptera, an order of insects with holocentric chromosomes. In these organisms, centromere and kinetochore activity is not restricted to a single locus (monocentric) but instead distributed along the entire length of each chromosome (holocentric) [37]. Strikingly, Lepidoptera have lost both CENP-A and CENP-C – proteins that are widely considered essential for initiating kinetochore assembly - yet they retain most components of the CCAN [38,39]. This raises the question of how kinetochore assembly is achieved in the absence of these canonical factors. Previous studies revealed that CENP-T plays a central role in this system providing the only known link between the inner and the outer kinetochore complex [39].

Recent structural analyses of purified *Bombyx mori* (silkmoth) CCAN components assembled on DNA revealed an overall architecture similar to that of vertebrate CCAN, including the ability to encircle DNA within a central closed chamber [40] (Figure 1A). In addition, these studies identified a previously uncharacterized CCAN subcomplex, termed the Centromere subunit (CS) module, that is not found at the vertebrate CCAN. This module is evolutionarily related to the fungal Dam1/DASH complex, which is known for its role in microtubule binding [41–43]. However, in *B. mori*, the CS module functions instead as a structural scaffold within the inner kinetochore [44]. The combination of missing canonical components, together with the presence of new elements, raises questions about the CCAN assembly, connectivity and stabilization in this system.

**Figure 1:**
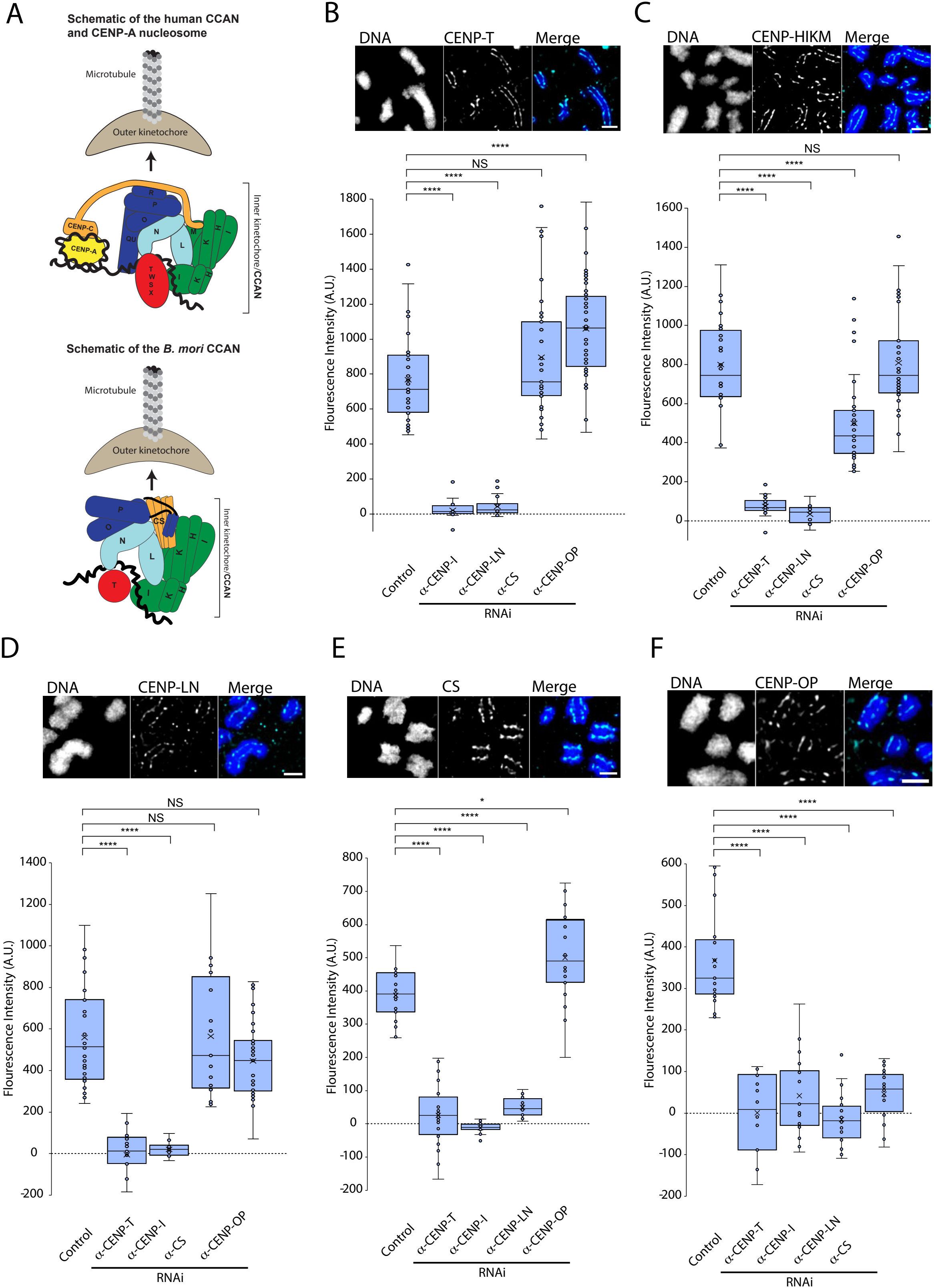
Hierarchy of the *B. mori* CCAN complex. **(A)** Schematic of *B. mori* CCAN complex composed of various subcomplexes or components that assemble on centromeric DNA. CCAN recruits the outer kinetochore complex that binds to spindle microtubule. **(B-F)** Top: Representative immunofluorescence images showing DAPI-stained *B. mori* mitotic chromosomes (blue) immunostained for various CCAN components or subcomplexes (cyan). Scale bar: 2μm. Below: Quantification of mean immunofluorescence intensity for CCAN component or subcomplex shown above in the control or upon CCAN depletion. Signal intensities of 20 and 45 chromosomes was quantified for each condition. Boxed regions correspond to data between the first and third quartile. Whiskers extend to the lower and highest data points, excluding outliers, which are shown as dots. P-values were generated from unpaired t-test (Kolmogorov-Smirnov test) between distributions (**** p ≤ 0.0001, *** p ≤ 0.001, ** p ≤ 0.01, * p ≤ 0.05).

Here, we build on these findings using *B. mori* as a model to further investigate kinetochore organization in holocentric insects. We define the assembly hierarchy of the inner kinetochore and refine the role of CENP-T within this framework. In particular, we identify and functionally characterize conserved sequence regions of CENP-T that have not been previously examined, assessing their contribution to kinetochore assembly and mitotic fidelity. Together, our results provide a more detailed understanding of how kinetochore components are organized and stabilized in the absence of CENP-A.

## Results

### A complete assembly hierarchy of the *B. mori* CCAN

Previous studies have defined localization dependencies among several CCAN subcomplexes in mitotic cells using a combination of RNAi-mediated depletion and immunofluorescence analyses in a *B. mori*-derived cell line, employing antibodies against various *B. mori* CCAN components and subcomplexes [39,44]. In these studies, antibodies against *B. mori* CENP-LN did not yield a detectable immunofluorescence signal on mitotic chromosomes in intact cells. Here, using mitotic chromosome spreads, we were able to detect the CENP-LN subcomplex and analyze its chromosomal localization. Together with previously published antibodies against *B. mori* CENP-T, CENP-HIKM, CENP-OP, and CS, these tools enabled us to systematically determine all pairwise localization dependencies among CCAN subcomplexes. The efficiency of depletion of each targeted component or subcomplex was confirmed by immunofluorescence analysis on mitotic chromosome spreads (Figure S1).

Our results show that the localization of CENP-T, CENP-HIKM, and the CENP-LN complex is mutually interdependent. The immunosignal of each complex is completely abolished upon depletion of either of the other two (Figure 1B, C, and D). In contrast, the localization of these three complexes is unaffected by depletion of CS or CENP-OP (Figure 1B, C, and D). Furthermore, CS localization is disrupted in cells depleted of CENP-T, CENP-HIKM, or CENP-LN, but remains intact upon CENP-OP depletion (Figure 1E). Conversely, CENP-OP recruitment is abolished upon depletion of any of the other four subcomplexes (Figure 1F).

Taken together, these findings establish a complete hierarchical organization of the *B. mori* CCAN. The DNA-proximal complexes CENP-T, CENP-HIKM, and CENP-LN form a mutually dependent core. These results are consistent with structural studies indicating that they assemble into a stable complex, forming a central - chamber that encloses nucleosome-free DNA [44]. CS is recruited downstream, where it likely contributes to further stabilization of this core structure, while CENP-OP is recruited last, functioning as a peripheral component dependent on the prior assembly of all upstream subcomplexes.

### Evaluating the contribution of conserved sequence motifs for CENP-T function

CENP-T is a central component of the *B. mori* CCAN, as in the absence of CENP-C, it currently represents the only known pathway for recruitment of the microtubule-proximal outer kinetochore [39]. The C-terminus of CENP-T folds into an unconventional histone fold domain that directly binds DNA [44,45]. In addition, the C-terminal region interacts with other CCAN subcomplexes, including CENP-N and the CENP-HIKM complex[44,45], while the N-terminus of CENP-T recruits components of the outer kinetochore [39].

To further investigate CENP-T function, we leveraged multiple annotated genomes from diverse Lepidoptera species to identify conserved sequence motifs (Dataset 1). In contrast to the relatively conserved N- and C-terminal regions, the central portion of CENP-T is largely unstructured, variable in length, and poorly conserved across species. Nevertheless, we identified three short, conserved motifs, two located in the N-terminal region (motif A and B) and one positioned upstream of the histone fold domain (motif C) (Figure 2A and B). The internal conserved motif C overlaps with a short α-helix that, together with the C-terminal region of CENP-T, represents one of the few structured elements resolved in the cryo-EM structure of the *B. mori* CCAN. This helix interacts with components of the CENP-HIKM complex, thereby constituting a second interaction interface between CENP-T and this subcomplex [44].

**Figure 2:**
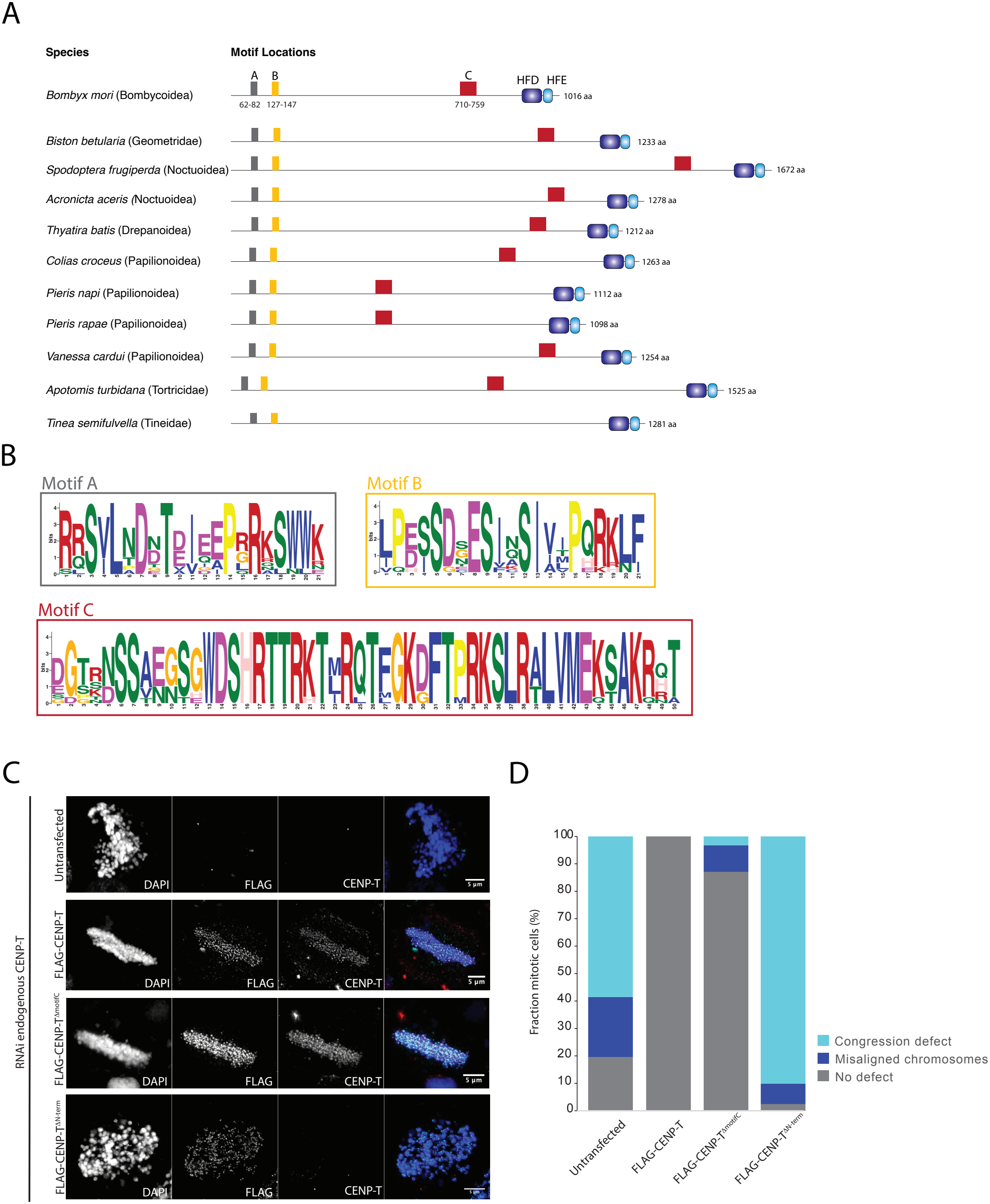
Identification and characterization of conserved sequence motifs for CENP-T function. **(A)** Schematics of CENP-T orthologs of different lepidopteran species [55–67] indicating the position of histone fold domains (HFD, purple), 2-helical CENP-T extensions (HFE, light blue) and three identified conserved sequence motifs (motif A – grey, motif B – yellow, motif C – red). Amino acid coordinates of the three motifs in the *B. mori* CENP-T are shown below the schematic. **(B)** Sequence logos of predicted motifs. Statistical significance of the motif are as follows: motif A *E* = 7.9×10^−99^; motif B *E* = 4.9×10^−81^; motif C *E* = 3.7×10^−271^ **(C)** Representative examples of untransfected or transfected cells expressing FLAG-CENP-T, FLAG–CENP-T^ΔmotifC^ or FLAG–CENP-T^ΔN-term^ stained with anti-FLAG, anti-CENP-T, and DAPI. Scale bar, 5 μm. **(D)** Fraction of cells no defects (grey), unaligned chromosomes (dark blue) or congression defects (light blue) upon endogenous CENP-T depletion in lines expressing FLAG-CENP-T, FLAG–CENP-T^ΔN-term^ or FLAG–CENP-T^ΔmotifC^. Untransfected n=41; FLAG-CENP-T n=24, FLAG–CENP-T^ΔmotifC^ n=31, and FLAG–CENP-T^ΔN-term^ n=41 (n=cells).

Next, we sought to evaluate the functional relevance of the N-terminal region containing motifs A and B, as well as the internal motif C for CENP-T localization and mitotic progression. To assess the role of the N-terminus, we depleted endogenous CENP-T by RNAi while expressing an RNAi-resistant 3×FLAG-tagged truncated version lacking the first 220 amino acids (hereafter referred to as FLAG–CENP-T^ΔN-term^). We found that FLAG–CENP-T^ΔN-term^ localized to mitotic chromosomes in a manner reminiscent to endogenous CENP-T or an ectopically expressed RNAi-resistant wild-type 3×FLAG–CENP-T control (FLAG-CENP-T) (Figure 2C). However, unlike FLAG-CENP-T, cells expressing FLAG–CENP-T^ΔN-term^ accumulated in mitosis and exhibited severe chromosome segregation defects, similar to those observed upon depletion of endogenous CENP-T (Figure 2D). To investigate the role of the internal motif C, we performed analogous experiments using an RNAi-resistant 3×FLAG-tagged CENP-T variant lacking amino acids 714–779 (hereafter referred to as FLAG–CENP-T^ΔmotifC^), thereby removing motif C. FLAG–CENP-T^ΔmotifC^ showed no detectable localization defects (Figure 2C) but, in contrast to cells expressing the N-terminal truncation, largely rescued mitotic progression (Figure 2D), suggesting that motif C makes only a minor contribution to CENP-T function and CCAN stabilization.

Together, our results suggest that the N-terminal region of CENP-T is dispensable for its localization to mitotic chromosomes but remains essential for proper mitotic progression, likely through its role in recruiting outer kinetochore components. On the other hand, the motif C plays a comparatively minor role in CENP-T function.

### A model for the CENP-T-outer kinetochore interactions in lepidoptera

As mentioned earlier, the N-terminus of CENP-T serves as the receptor for the outer kinetochore through its interactions with the Mis12 complex (KMN network), and up to two additional independent Ndc80 complexes. Furthermore, these interactions are regulated by the kinase Cdk1 [17,46]. Given the presence of two conserved motifs in the CENP-T N-terminus and the loss of function phenotype upon mutating these sites, we next sought to model the interactions these regions could make with the Mis12C and Ndc80C using AlphaFold3 [47].

We modelled the interactions between CENP-T^1-220^ independently with the Spc24/25 heterodimer and the Mis12C (Mis12, Dsn1^34-179^, Nsl1, and Nnf1). This independent approach could enable us to avoid folding of Mis12C and Ndc80C to form a KMN-like structure, and to obtain a linear resolution of the binding sites across CENP-T^1-222^, if present.

The CENP-T-Spc24/25 interaction was modelled with reasonable confidence wherein the same interaction interface was consistently picked up across different AlphaFold models (Figure 3, S2A). The CENP-T: Spc24/25 interface spans CENP-T residues 77–144 aa, spatially separated into two clusters. The N-terminal cluster (77–114 aa) engages Spc24/25 heterodimer by forming a hydrophobic core that is stabilized by strong salt bridges flanking it (Figure S3A). A smaller secondary contact interface is formed by the loop following the helices (C-terminal cluster,139–144 aa) and is stabilized by electrostatic interactions.

**Figure 3:**
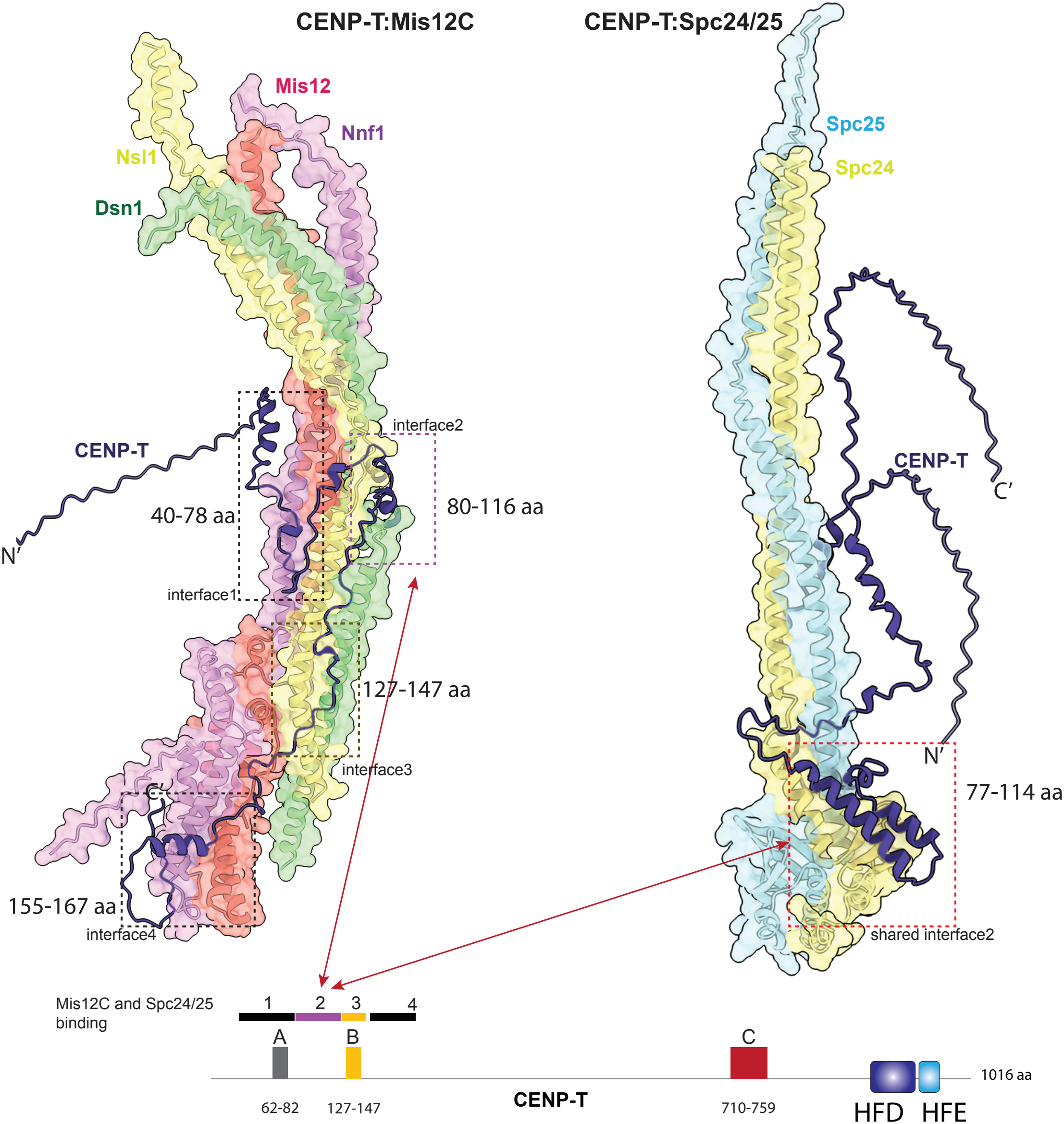
A model for CENP-T: outer kinetochore interaction in Lepidoptera. Cartoon representation of the AlphaFold models depicting the CENP-T^1-222^: Mis12C (left) and CENP-T: Spc24/25C interactions (right). A line diagram depicting the linear distribution of sequence features such as the conserved motifs A, B C, the histone fold domain (HFD), the histone fold extension (HFE), and the four major interfaces with the Mis12C is shown in the bottom. Dashed boxes mark the interaction interfaces shown in the line diagram. The red arrows indicate overlapping binding sites for the Mis12C and Ndc80C in CENP-T.

Unlike with the CENP-T: Spc24/25 complex, AlphaFold 3 failed to predict the interactions between CENP-T and Mis12C with high confidence evident from the poor metrics (PAE and iPTM) at the interfaces (Figure S2B). Nevertheless, we could detect physiologically feasible interaction interfaces in our model (Figure 3, S3B-E). The interfaces 1 (CENP-T^40-78^: Nsl1-Nnf1), 3 (CENP-T^127-147^: Dsn1-Nsl1), and 4 (CENP-T^155-167^:Mis12-Nnf1, and Nsl1) are stabilized by extensive electrostatic interactions which are additionally supported by the packing of hydrophobic residues in the case of interfaces 1, and 4. The interface 2 (CENP-T^80-116^: Dsn1-Nsl1, Nnf1) is primarily anchored by the hydrophobic and aromatic contacts and are stabilized by salt bridges formed by aspartates in this region. Given the sequence conservation in the motifs A and B, we detected them both in the CENP-T: Mis12C interface in our model.

It should also be noted that the same region forms the interface 2 between CENP-T and Mis12C subunits is also predicted to interact with the Spc24/25 heterodimer (Figure 3). It is still possible that the current structure prediction algorithms are not sensitive enough to detect additional Ndc80 binding motifs in the largely unstructured CENP-T N-terminus. However, in the absence of sequence conservation upstream of motifs A and B like the ones observed in humans, our current structure predictions support a model wherein Mis12C and Ndc80C have overlapping binding sites in CENP-T.

## Discussion

The turnover of kinetochore proteins across cell cycle requires periodic cycles of disassembly and assembly. In most known systems, the proteins CENP-A and CENP-C are critical factors that dictate the stepwise assembly of other inner (CCAN) and outer kinetochore proteins [15,19,26,36,48,49]. Despite the absence of these factors, this and previous studies reveal that the lepidopteran CCAN assembles itself on the linker DNA in a hierarchical manner. The CENP-T, -HIKM, and -LN complexes form an interdependent core which then drives the localization of the recently identified CS module, and eventually the CENP-OP complex [39]. Besides this variation in the assembly dynamics, another unique feature of the B. mori CCAN is its propensity to form dimers in vitro [44].

Previous structural studies showed that the CCAN in a dimeric state showed enhanced DNA-binding affinity [44]. Dimerization between the two modules is mediated by multiple CCAN components, including the C-terminal region of CENP-T. However, mutations targeting residues of CENP-T located at the dimerization interface only mildly affected complex dimerization *in vitro* and did not cause strong chromosome segregation defects in cells, suggesting that additional interfaces may contribute to stabilizing CCAN dimers [44].

In this study, we identify three conserved motifs in CENP-T. The hyper-conserved internal motif C also maps to a structured α-helix visible in the cryo-EM reconstruction of the *B. mori* CCAN. However, deletion of motif C did not substantially impair mitotic progression. One possible explanation is that motif C contributes redundantly to CCAN function and therefore becomes important only in combination with additional mutations affecting CCAN architecture. In the context of CCAN dimerization, it is possible that the motif C participates in inter-complex bridging. Because the motif C α-helix interacts with the HIKM complex, one possibility is that motif C from a CENP-T molecule in one CCAN module of a dimer binds to the HIKM subcomplex of the opposing CCAN module, and vice versa, thereby helping to stabilize and bridge two adjacent CCAN complexes. To explore this possibility, future studies could test this hypothesis by combining deletion of motif C with previously described CENP-T dimerization mutants to determine whether this leads to more pronounced defects in CCAN dimerization or chromosome segregation.

Multivalency at the outer kinetochore is known to have synergistic effects on microtubule binding and tracking the depolymerizing ends [46,50,51]. Consistently, species such as chickens and humans seem to have evolved additional Ndc80C receptors on CENP-T that are functionally regulated by Cdk1 kinase [17,46]. These studies also reveal that at least two Ndc80 molecules per CENP-T are essential for proper outer kinetochore function. Although we detected a cluster of Cdk1 consensus sites at the CENP-T N-terminus, we were unable to detect CENP-T-Ndc80 interfaces that did not overlap with sites of Mis12C binding. Despite the limitations like the low confidence CENP-T: Mis12C predictions, the absence of additional conserved motifs at this region points towards the possibility of competitive binding of these outer kinetochore complexes with CENP-T. This is reminiscent of the *S. cerevisiae* kinetochores with mutually exclusive association of CENP-T with Mis12C and Ndc80C detected at different stages of mitosis [52,53]. Considering the loss of CENP-C pathway in *B. mori*, the lack of additional Ndc80 recruitment sites in CENP-T is intriguing. The implications of this deviation from the vertebrate kinetochores and any potential role of holocentric nature of chromosomes remain to be studied.

Apart from the consensus Cdk1 sites detected at the very N terminus of CENP-T, the two N-terminal motifs identified in this study also contain conserved serine and threonine residues (Figure 2B). Future studies could aim to test whether conserved serine or threonine residues act as non-canonical Cdk1 phospho-sites and whether their modification regulates the recruitment of outer kinetochore proteins.

Beyond studying kinetochore assembly dynamics in *B. mori*, the reagents developed here are likely to have broader applicability across holocentric Lepidoptera, although their transferability will depend on sequence conservation. The antibodies described in this study were raised either against conserved regions of individual CCAN components or against reconstituted multi-subunit complexes, which increases the likelihood of cross-reactivity. Importantly, the CENP-T antibody was generated against a combination of epitopes derived from both *B. mori* and *S. frugiperda*, thereby incorporating sequence variation across species at the design stage. Indeed, the N-terminal region of CENP-T that was used as an immunogen displays some degree of conservation across Lepidoptera (Fig. S4A), and the antibody has already been shown to recognize CENP-T in *Plodia interpunctella*, supporting its cross-species applicability [54].

Similarly, antibodies raised against assembled CCAN subcomplexes (CS, CENP-HIKM, CENP-OP, and CENP-LN) may benefit from the presence of multiple conserved epitopes distributed across subunits. To facilitate evaluation of transferability, we provide a percent identity matrix of the aligned corresponding CCAN components, along with their annotations and sequences (Fig. S4B and C, Dataset 1).

Among these, some components of the CENP-HIKM complex are comparatively more conserved across Lepidoptera, suggesting that these antibodies are promising candidates for cross-reactive applications.

The implementation of RNAi-mediated depletion approaches will likely require the establishment of RNAi-competent systems and species-specific optimization, and is therefore not immediately transferable. In this context, the availability of many lepidopteran cell lines represents an important resource, as they provide a potential platform to establish RNAi-sensitive systems (e.g., through expression of dsRNA uptake factors such as SID-1 as it was done for the *B. mori* derived cell line that is used here and previously) and to express candidate genes under strong constitutive promoters (i.e. baculoviral-derived promoters, or promoters of histones or tubulin genes described in this study), or regulatable promoters.

Together, these considerations highlight both the potential and the limitations of extending the toolkit developed in *B. mori* to other holocentric Lepidoptera. Nevertheless, such comparative analyses could provide important insights into the conservation and evolution of centromere regulation and kinetochore formation in a chromatin-context-dependent manner across holocentric Lepidoptera.

## Declaration of generative AI and AI-assisted technologies in the writing process

During the preparation of this work the author(s) used AI in order to check grammatical errors. After using this tool, the authors reviewed and edited the content as needed and take full responsibility for the content of the publication.

## Acknowledgements

We thank Stanislau Yatskevich for helpful suggestions on the manuscript. We would like to thank the Darwin Tree of Life and Psyche projects for making Lepidoptera annotations freely available. These resources were essential for the identification of CCAN components across multiple species.

## Figure legends

**Figure S1: Efficiency of RNAi-mediated CCAN depletions**

Representative immunofluorescence images showing DAPI-stained *B. mori* mitotic chromosomes (blue) immunostained for various CCAN components or subcomplexes (cyan). Scale bar: 5μm.

**Figure S2: Alphafold models for CENP-T interactions with the Mis12C and Ndc80C**

**(A)** Cartoon structures of all the 5 AlphaFold3 models of CENP-T: Spc24/25 complex superimposed and colored by confidence scores (pLDDT, b-factor) is shown on the left. The PAE matrix for the top ranked model is shown in right. **(B)** The two conformational classes for CENP-T: Mis12C complex, each represented by models 0-1, and models 2-5 respectively are shown superimposed and colored by confidence scores (pLDDT, b-factor). The PAE matrix for models 0 and 2, representative of both the conformational classes are presented below the models. **(C)** A side-by-side comparison of the extent of contacts predicted to be made by CENP-T in interfaces 1-4 in both of the conformational classes.

**Figure S3: The interaction interfaces between CENP-T and outer kinetochore subunits.**

**(A)** A closeup view of the interaction interface between CENP-T and Spc24/25 subunits is shown along with a rotated view of the right. The hydrophobic interactions mediated through the W80, W81 at the electrostatic interactions via the K83, E86, E96, E108, and E114 that potentially stabilize this interface are shown. **(B)** A snapshot of the interface 1 formed by CENP-T^39-78^ highlighting the extensive network of electrostatic and polar interactions (R62 with E140 of Nsl1, D68 with K41 and S38 of Nnf1, R77 with S51 of Nnf1) and the hydrophobic stacking of residues CENP-T-V65, L66, Nnf1-L133, L137, and Nsl1-Q40, Q44. **(C)** A zoomed-in view of the interface 2 formed by CENP-T^80-115^ depicting the hydrophobic interactions made with a complementary Dsn1-Nsl1surface (W80 with R54 of Nnf1, W81with E146 of Mis12, V113 with Y53/F55 of Nnf1, I115 with Y53 of Nnf1 and R67 of Dsn1). Additional stabilizing electrostatic interactions between CENP-T E93 and E113 with K58 and K56 of Nnf1 respectively are also presented. **(D)** A zoomed-out view of an extended unstructured region in CENP-T (residues 124-147, marked as interface 3) that maps to the conserved motif B and its interactions with the Dsn1 and Nsl1 subunits is shown. **(E)** A snapshot of the interface 4 formed by CENP-T^155–168^ highlighting the salt bridges (K155 and R165 of CENP-T and the supporting hydrophobic interactions.

**Figure S4: Conservation of CCAN components across representative Lepidoptera**

**(A)** Protein sequence alignment of the N-terminal region of CENP-T from representative lepidopteran species. The highlighted region in blue was used as the antigen for antibody production against CENP-T in *S. frugiperda* and *B. mori*. **(B)** Percent identity matrix of CCAN components from representative lepidopteran species relative to their *B. mori* orthologs. **(C)** Protein or transcript identifiers for CCAN orthologs identified in representative lepidopteran species. Transcript IDs are provided when the corresponding protein was not annotated and the ortholog could only be identified at the transcript level. For genes lacking annotation, genomic coordinates of the aligned regions are shown. In several cases, identified homologs were longer or shorter than the corresponding *B. mori* CCAN protein; these discrepancies likely reflect annotation inaccuracies rather than true differences in protein length. The amino acid sequences of all identified homologs are provided in Dataset 1.

## Methods

### *Bombyx mori* cell lines, culture conditions and plasmid transfection

Cultured silkworm ovary-derived BmN4-SID1 cell lines (RRID:CVCL_Z091) [68] were maintained in Sf-900 II SFM medium (Gibco Cat#10902-088) supplemented with 10% fetal bovine serum (Eurobio Cat#CVFSVF0001), antibiotic-antimycotic (Gibco Cat#15240-062), and 2 mM L-glutamine (Gibco Cat#25030-024) at 27 °C. Around 1-5 μg of plasmid DNA was transfected into 10^6^ BmN4-Sid1 (RRID:CVCL_Z091) cells using either XtremeGene (Roche) according to the manufacturer’s instructions [39]. For immunofluorescence experiments in Figure 2, cells were grown on coverslips before transfections and dsRNA targeting CENP-T (see below) was added two days after transfection.

### Plasmid construction for complementation studies

To generate the RNAi-resistant FLAG-CENP-T^ΔmotifC^ construct the corresponding cDNA encoding for the recoded *B. mori* CENP-T with an internal deletion of amino acids 714-779 was ordered from Twist Bioscience. The donor plasmid was digested using BamHI-HF, XhoI and NruI-HF, and cloned into a vector with a hygromycin resistance cassette and containing a 1 kb Tubulin promoter to generate pHyg_1KbTubulin_3xFlag_Delta(714-779)_recodedCenpT (referred to as FLAG-CENP-T^ΔmotifC^). Transformants were selected on LB plates supplemented with Hygromycin B, and confirmed by PCR and Nanopore sequencing.

The same cloning strategy was used for the N-terminal truncation of CENP-T (FLAG-CENP-T^ΔN-term^). The cDNA encoding for the recoded *B. mori* CENP-T lacking the N-terminal amino acids 2-213 was synthesized by Twist Bioscience and cloned into the vector with a hygromycin resistance cassette and containing a 1 kb Tubulin promoter to generate pHyg_1KbTubulin_3xFlag_Delta(2-213)_recodedCENP-T (referred to as FLAG-CENP-T^ΔN-term^).

The control plasmid (referred to as FLAG-CENP-T) encoding for the RNAi-resistant recoded wild-type CENP-T with an N-terminal 3xFLAG tag was published in [45].

### RNAi-mediated knock-down

For the mitotic chromosome spread analyses in Figure 1, BmN4-SID1 cells were incubated with 400 pg/μL dsRNA targeting various CCAN components for three days. For depletion of CENP-I cells were processed after this three day incubation. For the depletion of other CCAN components the medium was changed to add another 400 pg/μL dsRNA. Depletion of CENP-T was continued for another two days, depletion of CENP-LN, CS and CENP-OP was continued for another five days before processed for chromosome spreads as described below.

To evaluate the effect of CENP-T mutants described in Figure 2, dsRNA targeting endogenous CENP-T was added two days after transfection of the plasmid encoding the mutant and control plasmid, and continued for five days before fixation and staining. 200-400 bp dsRNAs were generated from DNA templates fused to T7 promoter using MAXIscript T7 Transcription kit (Thermo Fisher Scientific, Cat#AM1312).

### Mitotic chromosome spreads

BmN4-Sid1 cells were grown in 6-well plates and collected by mild centrifugation (300 g) at room temperature. Supernatant containing growth medium was decanted and cell pellet was gently re-suspended in hypotonic buffer (80% water, 20% PBS) that was added drop-wise under mild vortex to the cell pellet. Cells were incubated in hypotonic buffer for 30 minutes at room temperature. Swollen cells in hypotonic buffer were then aliquoted into disposable funnels and cytospun onto coverslips using a Shandon cytospin 3 centrifuge. Chromosome spreads were un-mounted from cytospin and were fixed immediately with 4% PFA for 10min at room temperature and processed for IF microscopy.

### Immunofluorescence (IF)

For mitotic chromosome spreads, samples were fixed with 4% paraformaldehyde (PFA), for 10 minutes at room temperature, washed 3 times in PBS-T for 5 minutes and blocked overnight at 4°C in 3% BSA-PBS-T. The following primary antibodies were used: rabbit polyclonal anti-*B. mori* CENP-T [39], mouse polyclonal anti-*B. mori* CENP-T [69], polyclonal mouse anti-*B. mori* CS1-4 [44], polyclonal rabbit anti-*B. mori* CENP-OP [44], polyclonal guinee pig anti-*B. mori* CENP-HIKM [44] and polyclonal rat anti-*B. mori* CENP-LN [44] generated by Covalab (Villeurbanne, FR) at the dilution 1:1000 in PBS-T (overnight at 4°C). Note, that an overnight incubation is particularly important for samples stained with anti-CENP-LN. This antibody did not produce a detectable signal in intact mitotic cells under any of the fixation conditions tested, including 4% PFA, ice-cold methanol, and acetone. For fluorescent conjugated secondary antibodies that were diluted at 1:1000 in PBS-T for 1 hour at room temperature we used goat anti-rabbit IgG Alexa Fluor 568 (Thermo Fisher Scientific Cat#A-11011; RRID:AB_143157), goat anti-rat IgG Alexa Fluor 568 (Thermo Fisher Scientific Cat#A-11077; RRID:AB_2534121), goat anti-mouse IgG Alexa Fluor 568 (Thermo Fisher Scientific Cat#A-11004; RRID:AB_2534072), goat anti-guinee pig IgG Alexa Fluor 594 (Thermo Fisher Scientific Cat#A11076; RRID:2534120), goat anti-mouse IgG Alexa Fluor 488 (Thermo Fisher Scientific Cat#A-11029; RRID:AB_2534088), donkey anti-rat IgG Alexa Fluor 488 (Thermo Fisher Scientific Cat#A21208; RRID:AB_2539794), goat anti-guinee pig IgG Alexa Fluor 488 (Thermo Fisher Scientific Cat#A11073; RRID:AB_2534117) and goat anti-rabbit IgG Alexa Fluor 488 (Thermo Fisher Scientific Cat#A11034; RRID:AB_2576217). DNA was stained with DAPI (Sigma Cat#D9542) and samples were mounted in Vectashield Antifade Mounting Medium (Vector Laboratories Cat# H-1000; RRID:AB_2336789).

For complementation assays of CENP-T wild-type or mutants, cells were grown on coverslips and fixed with 4% PFA followed by permeabilization using 0.3% Triton X-100 in PBS and blocked in 3% BSA-PBS. The following antibodies were used: anti-FLAG M2 mouse monoclonal (Sigma Cat#F1804; RRID:AB_262044) at 1:1000, anti-phospho Histone H3-Ser10 rat monoclonal (Sigma Cat#MABE939) at 1:1000 and rabbit polyclonal anti-*B. mori* CENP-T. For fluorescent conjugated secondary antibodies, we used goat anti-mouse IgG Alexa Fluor 488 (Thermo Fisher Scientific Cat#A-11029; RRID:AB_2534088) at 1:1000, goat anti-rabbit IgG Alexa Fluor 568 (Thermo Fisher Scientific Cat#A-11011; RRID:AB_143157) at 1:1000 and goat anti-rat IgG Alexa Fluor 633 (Thermo Fisher Scientific Cat#A-21094; RRID:AB_2535749) at 1:1000. DNA was stained with DAPI (Sigma Cat#D9542) and samples were mounted in Vectashield Antifade Mounting Medium (Vector Laboratories Cat# H-1000; RRID:AB_2336789).

### Microscopy

Images for quantification of CCAN component localization on mitotic chromosome spreads upon depletion of other kinetochore subunits were acquired in Leica Thunder microscope using a 63x objective (oil immersion, NA 1.4). The targeted component/subcomplex was acquired in the GFP channel to verify depletion efficiency while the CCAN component/subcomplex to be quantified was acquired in the red channel with fixed exposure time between experiments. The acquisition parameters separate for each CCAN components/subcomplex are as follows:

DAPI – 390 nm, excitation filter-375-405 nm; emission filter-420-450 nm GFP (depleted CCAN)-475nm, excitation filter-462-496 nm; emission filter-506-532 nm Red (quantified CCAN)-555 nm, excitation filter-542-566 nm; emission filter-578-610 nm

Signals were detected using a Leica k8 CMOS black thinned camera (2048*2048 pixels, pixel size 6.5* 6.5 μm), and sensor size (diagonal) of 18.8 mm. Quantification of fluorescence intensity was performed using the Fiji software (*57*) on unprocessed TIFF images.

Mitotic chromosomes were selected using the freehand selection tool. The mean fluorescence intensity of mitotic chromosomes was measured and corrected for background. For background correction, the average of mean intensities of three random circular regions placed outside the chromosome spread areas was determined and subtracted from the IF signal measure from each chromosome.

### Quantification of defects in CENP-T mutants

Images for the complementation assays were acquired in Leica Thunder microscope using a 63x objective (oil immersion, NA 1.4). All the cells in a given field were classified into untransfected mitotic cells (α-phosphoH3-S10P positive, α-FLAG negative), and transfected mitotic cells (α-phosphoH3-S10P positive, α-FLAG positive). To estimate the frequency of defective mitosis, untransfected mitotic cells (α-phosphoH3-S10P positive) or transfected mitotic cells (α-phosphoH3-S10P and α-FLAG positive) were classified into three categories: with no apparent mitotic defects, with alignment defects, or having congression defects.

### Motif analyses

Multiple Em for Motif Elicidation (MEME) of the meme-suite [70] was used in the classic mode to identify sequence motifs (zero or one occurrence per sequence) in CENP-T orthologs of 11 lepidopteran insects from different families restricted to discover 5 motifs. Two of the identified motifs overlapped the unconventional histone fold domains and 2-helical CENP-T extension. The other three motifs correspond to motifs A, B, and C in Figure 2.

### Alphafold modelling of CENPT-Mis12C and CENPT-Ndc80C respectively

#### CENPT^1-222^-Spc24/25 interactions

The following sequences were used for predictions using the Alphafold 3 web server [47].

`>bmCENPT_1-222`

MPSSKIPSPARSQGSLLTPRRHRTRSTRSVGSPARSNTPSRLTAIIMQNKEPSFVLSPLPRRSVLNDDTEVEEPQ RKSWWRKTLDENSRDILEVLEGNKVGETYEAVEEILNVEILSQEKKNYTSDLPDSSDSESINSIVMPQRKLFIQK ENVPKKKFGQLIDNRESLANVDKTTAHEKSVTVTTKSLFQNNKRKRVFPAAALNLSPNKTAVDKTKQCIVDPPQN QPRNIFGYRPAAKRK

`>bmSpc24`

MESEDWCAVLIDNIDNFFKTLDDKIEKEQQQLKASRMKTELETKLAQETKVHNELSERLAELSRRSGELDNVCASLQSCLTIADSDKNRLENAKETYQLVKELTGVRLDFSAPPNISKGYIKNESRKVLQPFEVDSADSNALWNLIQSVSGDWSDKENKPRN

`>bmSpc25`

MSTFEDDWNFQINIEDIEKKNFEEFEKSLRYINDHVFKLLEETFKTQRLDYNCGTGRSHDEELKLLIDKNKQLRQEVDNKTNEILILQTKYENYKKDQKLLSQEVKETHEAYLLTKKFYKKKLKMYYAIESREAEKETIFIQFFTECKKDPENYSVRLLRNTKLRHYQILQISPKIKIEKELKQKIYIPDDVSALLCCIRQEFLNIKQNKV

The different models derived from the predictions were analysed with UCSF ChimeraX-v1.11 [71]. The (PAE) matrix was generated by custom Python scripts extracting the two-dimensional error arrays directly from the raw AlphaFold3 output JSON files.

#### CENPT^1-222^-Mis12C interactions

The following Mis12C sequences were used for the predictions along with the same CENP-T^1-222^ sequence mentioned above.

`>bmDsn1_34-179`

PQAVTENLETISCKKDSLESLRTQNLNSYYEKLLLEKDQWKK EVNDRRNKYHDLRQQFQITVKAPSRSIMSYSALSNDDIEFLKAKPNLSKLIEAQQKLHKSVKEVMALVHRTQELDDIVLRNSEEKVTQITEYILENSTVEPLSH

`>bmMis12`

MIRTLPWSGGTDEEYETQLFSFGAQRLKIATRQMIEQKITLGIKDMEAYLRESLDLNETDKSTLTKACDKLVRLY CERASPSLEVIDCEIERILKVPENVLLPGDECQVEQMTDANYAQLKDEVALLRKRVERGALMEALLTAEEEELCT VEKVCESAKKDMEALDLVFKNADNSESLKQIQNETRFLCASTSFMKENDNNIFK

`>bmNnf1`

MSENLADLENDVEMLNSEVPFDNLVILKEFGNIVNLVKDEDFLETVPKAKLRRVKWLPMFNCLKQGIFDEMVQEI SNMWEYESMPEKLEILEKQKEKFNDVGACKKLWRPQLGDVKAQMKASDVQNLQNQKSLLESLAKEYEMRVNRLKN VISAKRGYLKALQLDLQKYQKKNEDFFSKISKKLECHDTFVSDIINNKINVEEESWTDKDLHFDEIK

`>bmNsl1`

MEDDMLETKCENLMNIVVESRKRFGKMCSEYELKSSSMENKILNLKIESFSNYRFKPKNSVPAISGEDTKEIEDFTVQLLERQKRIDELKNKLRNTQTVVLQLRNDKIGGKLRQPVDAELMLENAKSKQLQQL

We observed two distinct conformational classes in the models generated by AlphaFold. These are referred to as class 1(representing models 0-1), and class 2 (representing models 2-3) respectively (Figure S2B-C). Following further structure refinement by HADDOCK (Simulated annealing with centroid restrains followed by water refinement) [72,73], we find both the conformational classes to have comparable global refinement metrics, including similar HADDOCK scores, RMSD from the input structure, and buried surface area. Further, in both these classes, the flexible CENP-T backbone to treads through the Mis12 complex surface that are held together by three predominant interaction interfaces. However, the nature and quality of the interfaces vary between these models as explained below.

|  | Class 1 | Class 2 |
|---|---|---|
| HADDOCK score | -2062.0 +/- 1.1 | -2003.8 +/- 2.6 |
| Cluster size | 40 | 40 |
| RMSD from the overall lowest-energy structure | 0.2 +/- 0.2 | 0.1 +/- 0.1 |
| Van der Waals energy | -846.7 +/- 19.9 | -765.5 +/- 3.4 |
| Electrostatic energy | -4822.0 +/- 141.0 | -4982.1 +/- 29.5 |
| Desolvation energy | -250.9 +/- 8.7 | -242.0 +/- 0.5 |
| Restraints violation energy | 0.0 +/- 0.0 | 0.0 +/- 0.0 |
| Buried Surface Area | 30550.0 +/- 21.8 | 30742.2 +/- 58.6 |
| Z-Score | 0.0 | 0.0 |
| Buried surface area at CENP-T-Mis12 interface (manually estimated) | 4268.0 | 4554.4 |

The interface 1 (residues 65-78aa in class 1 and 39-78aa in class 2) is primarily formed by electrostatic interactions between CENP-T and the Mis12C surface. While this interface shows a restriced participation of CENP-T in class1, we could detect an extensive network of electrostatic and polar interactions (S40 that is also a consensus Cdk1 site, R62, D68, R77) that are further supported by packing of hydrophobic residues (V65, L66) in the class 2 model (Figure S2C). Strikingly, the conserved motif A detected in lepidopteran CENP-T sequences fall in this interface.

The interface 2 (residues 101-115aa in class 1 and 80-115 in class 2) in both classes are formed by hydrophobic interactions that pack the CENP-T helices onto the structural grooves in the Mis12C stalk. A minimal and localized interface is detected in class 1 models involving residues Y104, I110, L111, V113, and E104. In the case of class 2 structure, this interface begins substantially earlier in the sequence (W80/81, L92, V107, L111, V113, and E108/114) and incorporates a broader hydrophobic core together with peripheral electrostatic stabilization, resulting in a more continuous interaction surface (Figure S2C).

Interface 3 (residues ~155–168) is dominated primarily by electrostatic interactions and salt bridges in both conformational classes; however, class 2 displays a more coherent arrangement of basic residues from CENP-T interacting with an acidic Mis12C surface, particularly involving K155 and R165 (Figure S2C).

Considering the extent of interactions made by CENPT at each of these interfaces in both models, and the presence of conserved motif A in an interaction interface, we select conformational class 2 as the structure representing the interactions between CENP-T and Mis12C.

