## Supplementary figures and images for "Refining the assembly of CENP-A–independent kinetochores in Lepidoptera"

### Figure S1

#### Figure S1

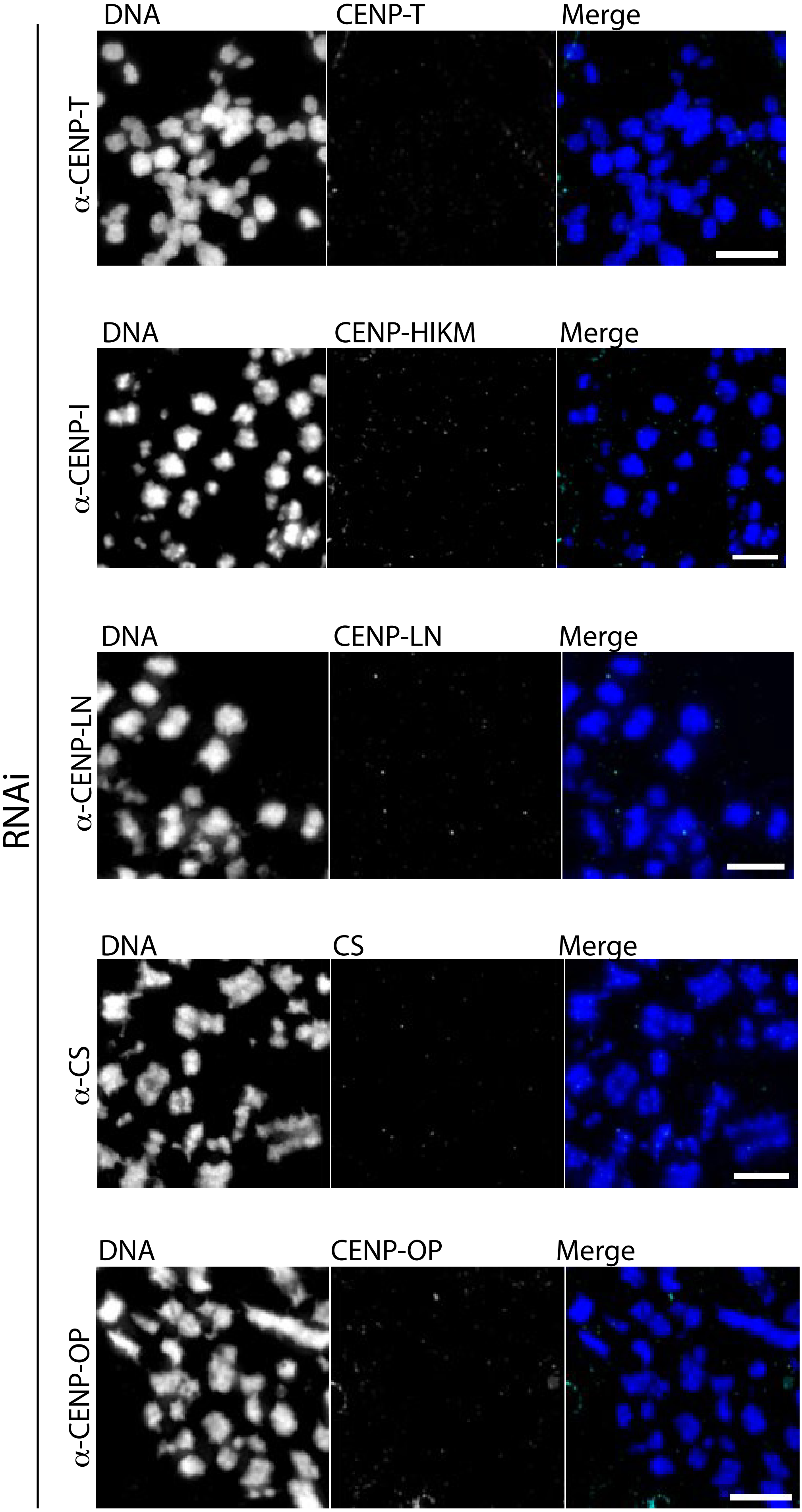

RNAi
α-CENP-T
DNA
CENP-T
Merge
α-CENP-I
DNA
CENP-HIKM
Merge
α-CENP-LN
DNA
CENP-LN
Merge
α-CS
DNA
CS
Merge
α-CENP-OP
DNA
CENP-OP
Merge

### Figure S2

#### Figure S2

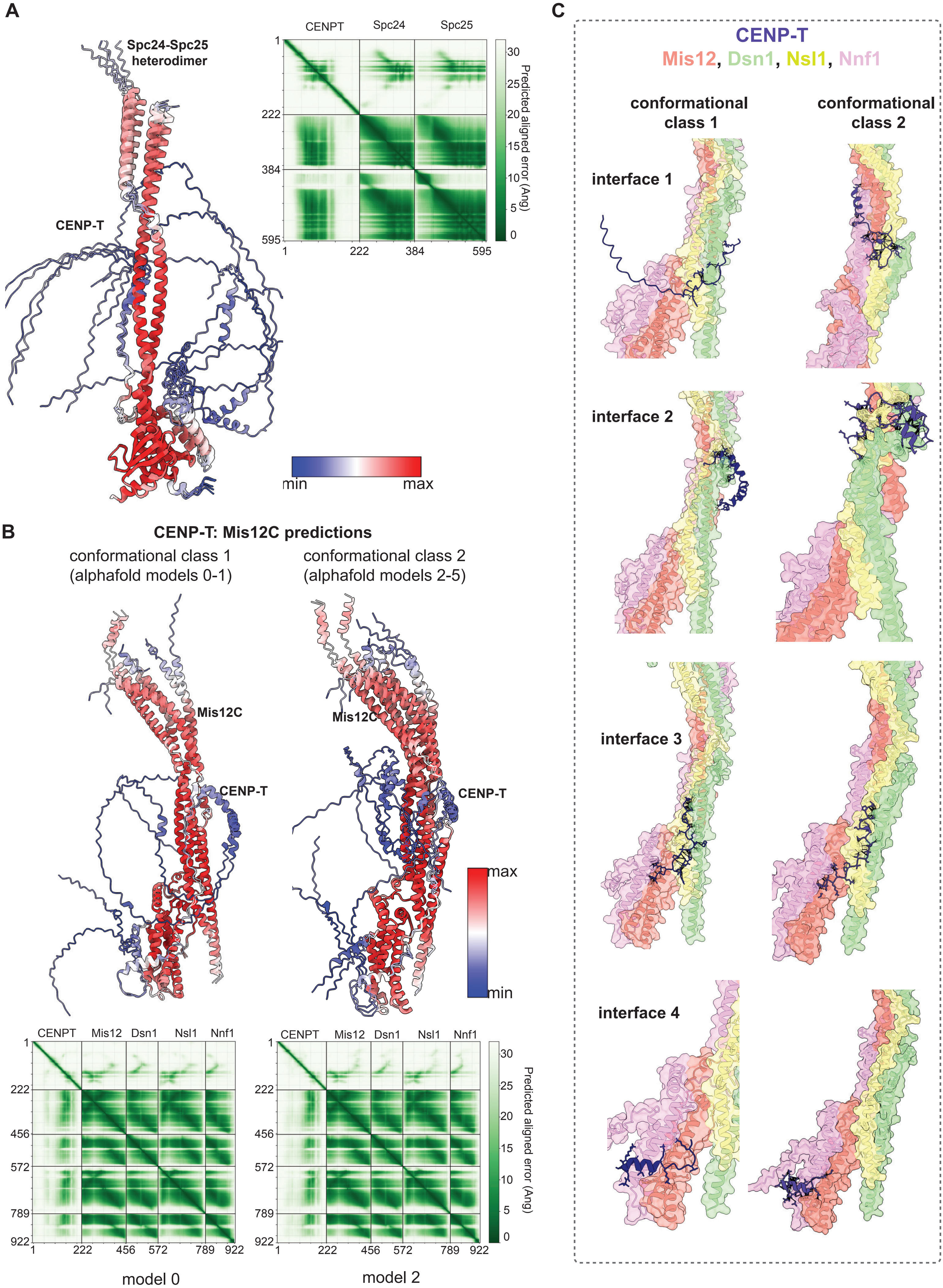

A
Spc24-Spc25 heterodimer
CENP-T
CENPT
Spc24
Spc25
1
222
384
595
1
222
384
595
30
25
20
15
10
5
0
Predicted aligned error (Ang)
min
max
B
CENP-T: Mis12C predictions
conformational class 1
(alphafold models 0-1)
conformational class 2
(alphafold models 2-5)
Mis12C
CENP-T
Mis12C
CENP-T
max
min
CENPT
Mis12
Dsn1
Nsl1
Nnf1
1
222
456
572
789
922
1
222
456
572
789
922
model 0
CENPT
Mis12
Dsn1
Nsl1
Nnf1
1
222
456
572
789
922
1
222
456
572
789
922
model 2
30
25
20
15
10
5
0
Predicted aligned error (Ang)
C
CENP-T
Mis12, Dsn1, Nsl1, Nnf1
conformational class 1
conformational class 2
interface 1
interface 2
interface 3
interface 4

### Figure S3

#### Figure S3

**A**

##### CENP-T:Ndc80C (Spc24/25 heterodimer) interactions

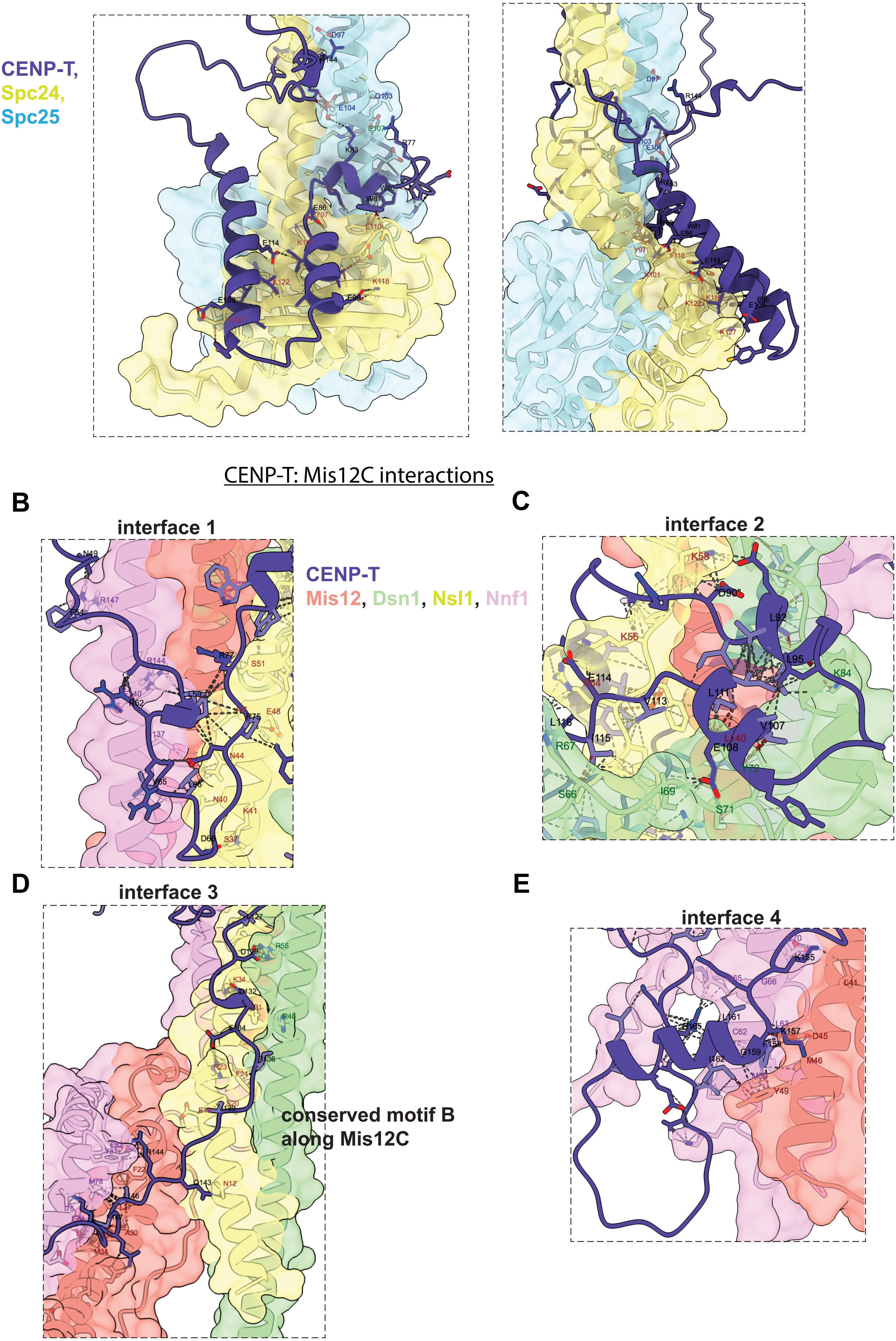
