## Supplementary material for "Refining the assembly of CENP-A–independent kinetochores in Lepidoptera": Figure S4

## A

```
                                                                                                 motif A                                                                motif B
Bombyx_mori            --MPSSKIPSPARSQGSLLTPR-RHRTRSTRSVGSPARSNTPSRLTAIIMQNKE---PSFVLSPLPTRRSVLNDDTEVEEPQRKSWWRKLDENSRDILE---VLEGNKVGET-YEAVEEILNVEILSQEKKNYTSDLPDSSDSESINSIVMPQRKL-FIQKENVPKKKFGQLIDNRESLA   169
Spodoptera_frugiperda  --MPKTKIPSPARSQGA-TTPK-RKKSRGSRSVCSPALSTASGRLTSLIDQFKEKNMESFALSPLN-RRSILNDDTAIEEPRRQSWWKKLKEDSHEIME---VLEENKVADSGNNAIEELIDIEVLSQEKKEYTLDLPESSDNESINSIVLPQRKL-FTQKENKPQKKFGQFSDNRETLA   171
Tinea_semifulvella     MSERRSRIPSPSRSHGAVTPRRRPRRSSGSQSVGSTSR---PLRLSTLAQR-----LNVDAMSPLPARRSVLADNTVIDEPRRRSWWNNLADKSSNVMS---VVGNNENH--NINDMMEDSDVEVNSQEEKYDTLDLPESSGSESFASIIIPEKHL-FTLKQ-KSQRRFTAISR---TLH   162
Pieris_napi            --MSKTSIPSPARSHGSITPRRVRALPKRTRSLASPSLKQT-PRLTNIME-------DAFQLSPLPQRQSILNDDTDIQEPLRKSWWKNLNENSRDMQE---LYENMNPP--VANNVLDDINIEPSS-PEKEFSIEIPDSSDGESIQSIATPQRKNIFSNKESTKQNYFKNMTIVQQ---   161
Pieris_rapae           --MSKTGIPSPARSHGAITPRRVRHPLKRTRSLASPSLKQT-PRLTNILE-------DAFQLSPLPQRQSILNDNTDIQEPLRKSWWKNLNDNSRDIQE---LYENMNPP--VANNVLDDINIEPSS-PEKEFSIEIPDSSDGESIQSIATPQRKNIFSNKERTKQNYFKNMTLVQQ---   161
Apotomis_turbidana     --------------------------------MASPARSDASVRLSSVVDKFIN--NDKFTMSPMK-RRSVLPDDTEIEAPRRASWWKRLEGSSRDVLE---ALDTNKMPDDL---LMEEYEF---EVEKDKQNQTVPESSDNESVASIVVPQRRL-FNQKK-QPQAKFGEIMGSHKSLG   134
Biston_betularia       MSNSRTRIPSPARSMPL-TPRR-RETPRKTRSVCSPARSTASGRLSCIIREDRE-QAISFVLSPMT-RRSVLTDNTDIEEPGRKLNLESSQPLSHAYHIHPHIIFIFTIFYSIHKFIILKLFFIYFSQEEKRYTLDLPDISDCESIQSIIIPHRKL-FKEKENQPQQKFDQF-GTRETLE   174
Colias_croceus         -MSNKSRIPSPARSHGA-VTPR-RYKPRKSRSVGSPSCSIGSTRLAPVVK-------DVMELSPMIGRRSVLNDGTEIIAPGRNSWWKNLDENSREVLD---VLQNKEMVDAI--NVLEDLDVEILSQGTKNYSVDLQHSSDEESIKSIVMPHRKL-FAGKENPTQKKFQDIIMKRRETL   164
Vanessa_cardui         --MPSSSKVSPARSQGV-TTPH-TRTSRRSRSVCSAK-SNTSLRLTTLIS-------DSFKLTPIANRQSVLNDETDIEIPGRKSWWKKLGENSRDVMD---VLENRDIPEVN--NVADEFDVEILSQEKKNYSIDLPESSDGESINSIVIPQRKL-FTQKEKQAQKKFGHIIDNRETLA   162
Thyatira_batis         --MPKTRIPSPARSQGGGLTPR-RNRSRRSHSVNSPGPSNTSGRLTALI-KFNENNMDSLVLSPMNSRLSVLTDTTEVGEPRRKSWWKKLQENSRDVLE---VLEHNEVVETN--NILDELDMELLSQEKQHHTVDLPEISDSESICSIVIPQRKL-FTQKENLPQNNYREIVGTRESMA   170
Acronita_aceris        --MPKTRVVSPARSQGVIATPK-RKKSRGSRSVCSPALSTASGRLTSLIDQFKDKNRQSFALSPLN-SRSVLNDNTDIEEPRRKSWWKKLDDNSQAVLE---VLKDNKVTDA-NNLIEELIDIEVLSQEKKNFTLDLPEISDTESINSIVLPQRKL-FTQKENQPQKKFGQLIGNRESLA   171
                                                       : *        **: :             ::*:    *:* * * :  * *    .     *                      :     .   .   .  .  : . *. **. **  *.::  *  *:   :  :  :

Bombyx_mori            NVDKT--TA--HEKSVTVTTKSLFQN--NKR-KRVFPAAALNLSPNKTAVDKTKQCIVDP        222
Spodoptera_frugiperda  KLHKT--NTQ-GDKTVNVGTRELFQN--AKRSKPIFPAALLNISPNKTAMDKTKENIL--        224
Tinea_semifulvella     KTIES-----EKTIALKASPKKLFKKT-LKRSRPQFPDALLNISTLTNKTNIDKTIEV--        214
Pieris_napi            KRKFSSQQSSDSDDSINIVPKKIFNYT-KDKSIGMLPKELLKNLKKDRA-NTSSSIEVPL        219
Pieris_rapae           KRKFSSQQSSDSDDSINIVPKKIFNYT-KDKSIEMLPKELLGNLKKDRA-NTSSSIEVPL        219
Apotomis_turbidana     RTKI-------EDESIEDAPKNLFNK--GPRNKPVFPAALLNSTNKTI--NKT--VEPET        181
Biston_betularia       KLHKT--NATASDKTVSTTTKELFQT--KQMLRPVFPAALLDISSSTTASEKTMTA-VVE        229
Colias_croceus         NSTETQKSRLEWDKDLSITPKSLFKR-QEKRPQPVFPAALLSISNNKTI-TTDKTLPPMQ        222
Vanessa_cardui         KLQKS--HVD--EKEIKIAPKNLFNQAPRPRTKPAFPAALLNLSSK--SVNKTKEMPTAE        216
Thyatira_batis         KINKT--NVVNEDKTLKSDVKTFFGH-AAKRTKPVFPAGLLNISNNAT-VNKTKEMVVKE        226
Acronita_aceris        KLHKS--NTTNIDKPVNVGARELFQN--VKRSKPMFPAALLEMSLNKTVAHKTKENLVVE        227
                       .              :    : :*           :*   *
```

## B

| | CENP-H | CENP-I | CENP-K | CENP-L | CENP-M | CENP-N | CENP-O | CENP-P | CS1 | CS2 | CS3 | CS4 |
|---|---|---|---|---|---|---|---|---|---|---|---|---|
| *Biston betularia* | 43.22 | 54.04 | 47.49 | 56.80 | 61.67 | 47.06 | 56.88 | 33.57 | 48.94 | 71.95 | 51.85 | 50.62 |
| *Spodoptera frugiperda* | 48.54 | 62.12 | 56.62 | 58.28 | 64.44 | 60.43 | 64.71 | 45.77 | 45.65 | 68.75 | 45.07 | 60.49 |
| *Acronicta aceris* | 46.44 | 60.93 | 46.91 | 57.33 | 67.60 | 58.20 | 61.18 | 43.45 | 42.86 | 70.00 | 39.66 | 53.73 |
| *Thyatira batis* | 36.11 | 58.63 | 55.87 | 57.53 | 60.56 | 53.11 | 54.81 | 40.00 | 56.63 | 71.60 | 40.85 | 61.73 |
| *Colias croceus* | 41.53 | 56.16 | 52.07 | 59.93 | 56.42 | 49.38 | 55.45 | 39.41 | 46.32 | 64.20 | 42.11 | 61.73 |
| *Pieris napi* | 36.44 | 44.98 | | 50.56 | 48.33 | 42.55 | 48.73 | 34.98 | 45.88 | 58.54 | 31.94 | 44.44 |
| *Pieris rapae* | 36.02 | 45.13 | 48.86 | 50.38 | 49.44 | 42.55 | 48.26 | 34.42 | | 57.32 | 36.73 | 45.68 |
| *Vanessa cardui* | 47.03 | 59.72 | 43.41 | 62.77 | 63.89 | 54.60 | 60.87 | 43.52 | | 69.14 | 40.85 | 60.49 |
| *Apotomis turbidana* | 42.44 | 53.46 | 47.91 | 50.00 | 62.22 | 54.07 | 41.21 | 34.27 | | 54.32 | 35.19 | 51.85 |
| *Tinea semifulvella* | | 43.46 | 30.99 | 35.42 | 42.20 | 33.55 | 45.14 | 25.12 | | 47.44 | 35.29 | 48.15 |

## C

| | CENP-H | CENP-I | CENP-K | CENP-L | CENP-M | CENP-N | CENP-O | CENP-P | CS1 | CS2 | CS3 | CS4 |
|---|---|---|---|---|---|---|---|---|---|---|---|---|
| *Bombyx mori* | KWMTBOMO06154 | KWMTBOMO02221 | XP_004924095.1 | KWMTBOMO11447 | XP_004928337.1 | KWMTBOMO06206 | KWMTBOMO09290 | KWMTBOMO14835 | KWMTBOMO01279 | KWMTBOMO05467 | KWMTBOMO00944 | 9OKB_D |
| *Biston betularia* | ENSBBTP00000016604.1 | ENSBBTP00000018323.1 | ENSBBTP00000015115.1 | ENSBBTP00000015566.1 | 12:10669763-10670302 | ENSBBTP00000010561.1 | ENSBBTP00000018356.1 | 28:1524768-1525364 | ENSBBTP00000004877.1 | ENSBBTP00000012158.1 | 27:2744441-2744602 | ENSBBTP00000008159.1 |
| *Spodoptera frugiperda* | XP_035457521.1 | XP_035446536.1 | XP_035449606.1 | XP_035434554.1 | XP_035437542.1 | XP_035457508.1 | XP_035429557.1 | XP_035453442.1 | XP_035443973.1 | XP_050559256.1 | KAF9809294.1 | KAF9793632.1 |
| *Acronicta aceris* | BRAKERAASP00000012602.1 | BRAKERAASP00000007463. | BRAKERAASP00000005911.1 | BRAKERAASP00000005401.1 | BRAKERAASP00000002716.1 | BRAKERAASP00000012619.1 | BRAKERAASP00000012204. | BRAKERAASP00000011241.1 | 15:7347976-7348119 | 4:3147063-3147197 | 27:1840600-1840773 | 19:9376510-9376710 |
| *Thyatira batis* | ENSBTYP00000011928.1 | ENSBTYP00000009041.1 | ENSBTYP00000002148.1 | ENSBTYP00000017795.1 | 14:7722072-7722614 | ENSBTYP00000013096.1 | ENSBTYP00000002985.1 | ENSBTYT00000013206.1 | ENSBTYT00000020674.1 | ENSBTYT00000005948.1 | ENSBTYT00000017983.1 | ENSBTYP00000000623.1 |
| *Colias croceus* | ENSCEUP00000002421.1 | ENSCEUP00000012277.1 | ENSCEUP00000030251.1 | ENSCEUP00000019325.1 | ENSCEUP00000001363.1 | ENSCEUP00000000503.1 | ENSCEUP00000001015.1 | ENSCEUP00000022481.1 | ENSCEUP00000027760.1 | ENSCEUT00000011759.1 | ENSCEUT00000004640.1 | ENSCEUT00000018371.1 |
| *Pieris napi* | ENSPNPP00015006319.1 | ENSPNPP00015026443.1 | | ENSPNPP00015030006.1 | 21:7955477-7956019 | ENSPNPP00015026258.1 | ENSPNPP00015007823.1 | ENSPNPP00015028687.1 | ENSPNPP00015010702.1 | ENSPNPT00015027678.1 | ENSPNPP00015000504.1 | ENSPNPT00015020958.1 |
| *Pieris rapae* | ENSPRPT00005017781.1 | ENSPRPP00005010240.1 | ENSPRPP00005027998.1 | ENSPRPP00005024929.1 | ENSPRPT00005002700.1 | ENSPRPP00005017092.1 | ENSPRPP00005015576.1 | ENSPRPP00005013922.1 | | ENSPRPP00005025223.1 | ENSPRPT00005007437.1 | ENSPRPT00005011499.1 |
| *Vanessa cardui* | ENSVCAP00000013061.1 | ENSVCAP00000023952.1 | ENSVCAP00000021614.1 | ENSVCAP00000021798.1 | ENSVCAT00000020666.1 | ENSVCAP00000009402.1 | ENSVCAP00000009582.1 | ENSVCAP00000002357.1 | | 11:12343516-12343851 | ENSVCAT00000032616.1 | ENSVCAT00000004702.1 |
| *Apotomis turbidana* | BRAKERATBP00010012208.1 | BRAKERATBP00010018575.1 | BRAKERATBP00010008285.1 | BRAKERATBP00010007322.1 | 15:14749025-14749564 | BRAKERATBP00010012402.1 | BRAKERATBP00010015934.1 | BRAKERATBP00010013022.1 | | BRAKERATBP00010020202.1 | 26:5267751-5267912 | 10:3259026-3259187 |
| *Tinea semifulvella* | | ENSTAEP00005001061.1 | ENSTAEP00005008094.1 | ENSTAEP00005016107.1 | 25:8110250-8110771 | ENSTAEP00005007498.1 | ENSTAEP00005000878.1 | ENSTAEP00005014632.1 | | ENSTAEP00005017530.1 | ENSTAET00005011336.1 | ENSTAEP00005006423.1 |
